# A lysosome-to-mitochondria calcium signaling axis controls mitochondrial transport and cancer cell invasion

**DOI:** 10.64898/2026.12.11.772805

**Authors:** Ibtissem Nabti, Nour Mrad, George T. Shubeita

## Abstract

The phosphatidylinositol 3-kinase (PI3K) pathway is frequently hyperactivated in cancer and represents a major therapeutic target. However, PI3K inhibition can paradoxically enhance tumor cell invasion, partly through redistribution of mitochondria toward the cell periphery. The mechanisms linking oncogenic signaling to mitochondrial positioning remain poorly understood. Here, we show that PI3K inhibition induces mitochondrial dispersal and enhances invasion across multiple cancer cell types, whereas restoration of perinuclear mitochondrial clustering suppresses this phenotype. Mechanistically, we identify a lysosome-to-mitochondria signaling axis that controls mitochondrial transport through calcium-dependent regulation of the Miro-kinesin machinery. PI3K-hyperactive cancer cells accumulate calcium within perinuclear lysosomes and release it locally, controlling the localization of mitochondria. We demonstrate that disrupting lysosomal calcium release, abolishing the calcium sensitivity of mitochondrial Miro proteins, or preventing Miro-mediated inhibition of mitochondria-bound kinesin each independently relieves transport inhibition and restores anterograde mitochondrial trafficking. Together, these findings identify the lysosome-to-mitochondria signaling axis as a key regulator of mitochondrial positioning downstream of PI3K signaling and reveal intracellular transport regulation as a potential therapeutic vulnerability in cancer. Finally, we demonstrate transforming this vulnerability into a therapeutic opportunity through extrinsic control of mitochondrial localization, providing a potential route to mitigating the unintended side-effect of PI3K-inhibiting antineoplastic drugs.

## Introduction

The PI3K signaling pathway is among the most frequently dysregulated pathways in human cancer, driving core cellular processes including proliferation, survival, metabolism, and migration (Fruman et al., 2017; Thorpe et al., 2015; Yang et al., 2019). Hyperactivation of the PI3K-Akt-mTOR axis is observed across a wide spectrum of malignancies, making it a central target for therapeutic intervention (Fruman et al., 2017; Castel et al., 2021). Accordingly, numerous PI3K pathway inhibitors have advanced into clinical development (Hanker et al., 2019; Castel et al., 2021; Davoodi-Moghaddam et al., 2023). However, their clinical efficacy has been limited by toxicity, feedback reactivation, and adaptive resistance, and in some settings PI3K inhibition can paradoxically increase tumor cell motility and invasion (Hanker et al., 2019; Castel et al., 2021; Caino et al., 2015).

Emerging evidence suggests that these pro-invasive effects are linked to intracellular organelle dynamics, particularly the redistribution of mitochondria (Caino et al., 2015). In PI3K-hyperactive cancer cells, mitochondria are often clustered in the perinuclear region, whereas PI3K inhibition promotes their relocalization to the cell periphery, where they support energy demanding processes such as lamellipodia formation and cell migration (Caino et al., 2015). Conversely, syntaphilin (SNPH) restrains mitochondrial trafficking and suppresses metastasis, highlighting the importance of transport regulation in cancer progression (Caino et al., 2016). Despite these advances, how PI3K signaling controls mitochondrial transport -and how its inhibition triggers mitochondrial redistribution during invasive adaptation- remains poorly understood.

Intracellular mitochondrial positioning is controlled by microtubule-based transport mediated by the opposing molecular motors kinesin-1 and dynein. Motor recruitment to mitochondria is coordinated by the adaptor proteins TRAK1 and TRAK2, which link kinesin and dynein to the mitochondrial Rho GTPases (Miro1/2) anchored in the outer mitochondrial membrane (Stowers et al., 2002; Guo et al., 2005; Rice and Gelfand., 2006; Brickley and Stephenson., 2011; van Spronsen et al., 2013; Glater et al., 2006; Fransson et al., 2006; MacAskill et al., 2009; Lopez-Domenech et al., 2018). Tight regulation of this transport system is essential for maintaining proper mitochondrial distribution and cellular homeostasis. Yet mechanistic details of how mitochondria positioning and distribution are regulated remain poorly understood. We recently identified a mechanism in which the microtubule-associated protein MAP4, acting downstream of glycogen synthase kinase 3β (GSK3β), regulates mitochondrial positioning by modulating kinesin-1-driven transport (Nabti et al., 2022). In this context, MAP4 phosphorylation promotes tethering of mitochondria to microtubules, impairing kinesin-1 force generation and biasing transport toward dynein-dependent perinuclear accumulation (Nabti et al., 2022).

Given that GSK3β activity is itself regulated downstream of PI3K signaling, and that similar perinuclear mitochondrial clustering is observed in cancer cells, these findings raise the possibility of a shared mechanistic framework linking oncogenic signaling to organelle transport. Elucidating this connection is critical, as it may reveal new strategies to mitigate the pro-metastatic consequences of PI3K-targeted therapies. Here, we investigate the molecular basis of mitochondrial positioning in cancer cells and its regulation by PI3K signaling, with the goal of identifying actionable mechanisms that couple intracellular transport to tumor cell behavior.

## Results

### 1. Inhibition of PI3K induces mitochondrial dispersal and enhances cancer cell invasion

To define conditions for effective PI3K inhibition, we optimized the concentration of the PI3K inhibitor PX-866 in the human lung cancer cell line A549. PX-866 robustly suppressed PI3K signaling, as indicated by the siginificant reduction in phosphorylation of the downstream effector Akt (p-Akt), confirmed by both Western blotting and immunofluorescence (Fig. 1A-C).

**Figure 1.**
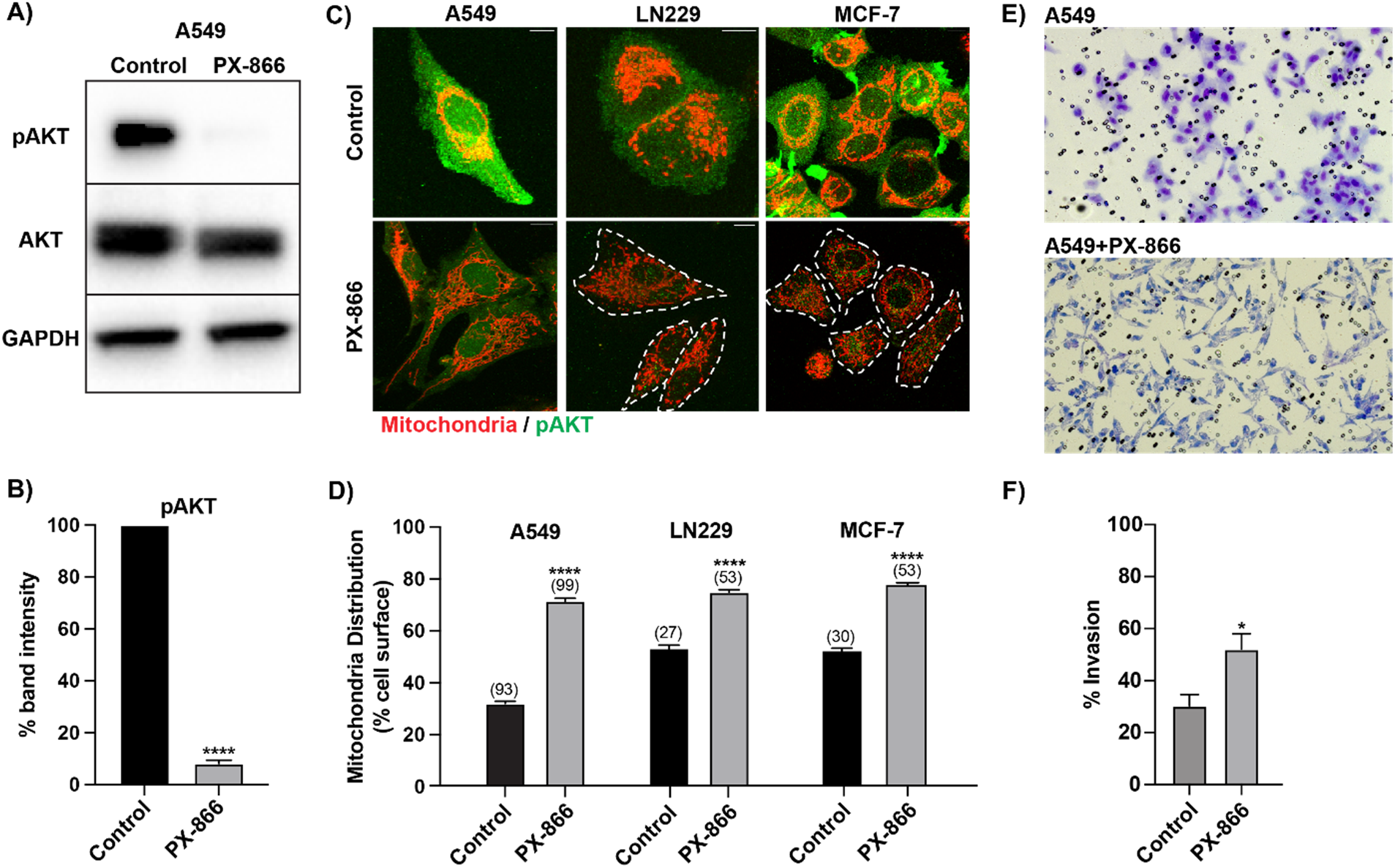
PI3K inhibition induces mitochondrial dispersal and promotes cancer cell invasion. (A) Western blot and (B) densitometric analysis of pAKT in extracts from control and PX-866-treated A549 cells (n=3). Total Akt was used to control for overall Akt protein abundance and GAPDH was used as a loading control. (C) Representative images of control and PX-866-treated A549, LN229 and MCF-7 cells immunostained for pAKT (green) and mitochondria (red). (D) Analysis of mitochondria distribution, expressed as % of total cell surface area, in A549, LN229 and MCF-7 cells in the absence or presence of PX-866. (E) Representative images of control and PX-866-treated A549 cells following invasion through Matrigel-coated Transwell inserts. (F) Quantitative analysis of cell invasion. Scale bars, 10 µm. All results expressed as mean ± SEM. *P<0.05 and ****P<0.0001. The number of analyzed cells is shown in parentheses.

We next examined whether PI3K inhibition alters mitochondrial organization. In untreated A549 cells, mitochondria were predominantly clustered in the perinuclear region. In contrast, PX-866 treatment induced a pronounced redistribution of mitochondria toward the cell periphery, resulting in a dispersed network (Fig. 1C,D). This phenotype is consistent with previous reports (Caino et al., 2015). To assess the generality of this response, we extended the analysis to additional cancer cell lines: human glioblastoma (LN229) and breast adenocarcinoma (MCF7), where PI3K inhibition similarly promoted mitochondrial dispersal (Fig. 1C,D), indicating that this effect is conserved across different tumor types.

Finally, to determine the consequences of PI3K inhibition and mitochondrial redistribution on cancer cells invasion, we performed Matrigel-coated Transwell invasion assays. PI3K inhibition using PX-866 significantly increased the number of A549 cells invading through the extracellular matrix barrier compared to control non-treated cells (Fig. 1E,F). This increase in invasion and mitochondrial dispersal upon PI3K inhibition, confirms previous reports (Caino et al., 2015) and support a functional link between PI3K inhibition-induced mitochondrial repositioning and enhanced tumor cell invasiveness.

### 2. Dual inhibition of PI3K and GSK3β restores mitochondrial positioning and suppresses invasion

Given the strong association between mitochondrial redistribution and increased invasion, we next asked whether restoring mitochondrial perinuclear positioning could reverse this phenotype. We previously showed that mitochondria in GSK3β-depleted mouse embryonic fibroblasts (GSK3β⁻/⁻ MEFs) exhibit perinuclear clustering similar to that observed in PI3K-hyperactive cancer cells (Nabti et al., 2022; an example is shown in Fig. 5E). Because GSK3β is negatively regulated by PI3K-Akt signaling (Cross et al., 1995), which is reversed upon PI3K inhibition, we tested whether co-inhibition of GSK3β could counteract the effects of PI3K inhibition. While treatment of A549 cells with PX-866 alone induced mitochondrial dispersal, co-treatment with the GSK3β inhibitor LiCl restored a predominantly perinuclear mitochondrial distribution (Fig. 2A,B), and significantly suppressed invasion, reducing it to levels significantly lower than those observed in both PX-866-treated A549 cells and untreated controls (Fig. 2C).

**Figure 2.**
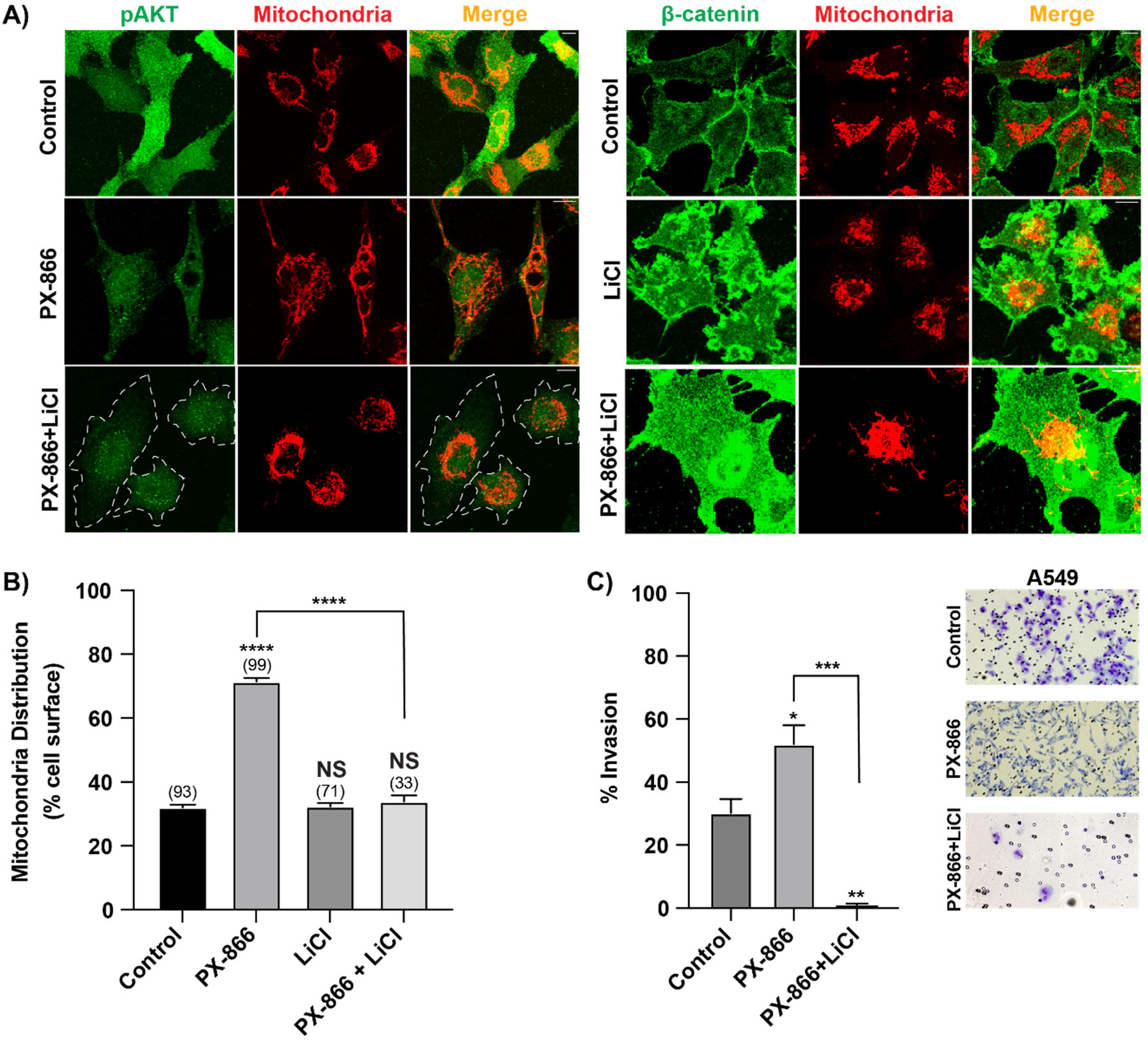
GSK3β inhibition restores perinuclear mitochondrial positioning and suppresses invasion following PI3K inhibition. (A) Representative images of untreated control A549 cells and cells treated with PX-866, LiCl, or PX-866+LiCl, immunostained for p-Akt or β-catenin (green) and mitochondria (red). (B) Analysis of mitochondria distribution, expressed as % of total cell surface area, in untreated-control A549 and cells treated with PX-866, LiCl, or PX-866+LiCl. (C) Representative images and Quantitative analysis of control, PX-866 and PX-866+LiCl-treated A549 cells following invasion through Matrigel-coated Transwell inserts. Scale bars, 10 µm. All Results were compared with control or to each other where indicated and expressed as mean ± SEM. **^NS^**P>0.05, *P<0.05, **P<0.01, ***P<0.001 and ****P<0.0001. The number of analyzed cells is shown in parentheses.

Together, these findings demonstrate that reprogramming mitochondrial positioning through modulation of the PI3K-GSK3β axis can counteract the enhanced invasiveness associated with PI3K inhibition.

### 3. Distinct mechanisms underlie mitochondrial perinuclear clustering in cancer cells and GSK3β⁻/⁻ fibroblasts

In GSK3β⁻/⁻ MEFs, we previously showed that mitochondrial positioning is regulated by the phosphorylation status of the microtubule-associated protein MAP4 (Nabti et al., 2022). Specifically, MAP4 phosphorylation promotes its interaction with both mitochondria and microtubules, generating a tether that impairs kinesin-1-driven force generation and biases mitochondrial movement toward dynein-dependent perinuclear accumulation (Nabti et al., 2022). Given that GSK3β is negatively regulated by PI3K-Akt signalling, a similar mechanism may be responsible for mitochondrial redistribution in cancer cells. To determine whether that is the case, we first examined MAP4 localization and phosphorylation in A549 cells. Similar to the GSK3β⁻/⁻ MEFs, immunostaining revealed that MAP4, like mitochondria, is enriched in the perinuclear region (Fig. 3A). However, Phos-tag electrophoresis followed by immunoblotting showed no detectable MAP4 phosphorylation in A549 cells (Fig. 3), in contrast to GSK3β⁻/⁻ MEFs where MAP4 is phosphorylated (Fig. 3B).

**Figure 3.**
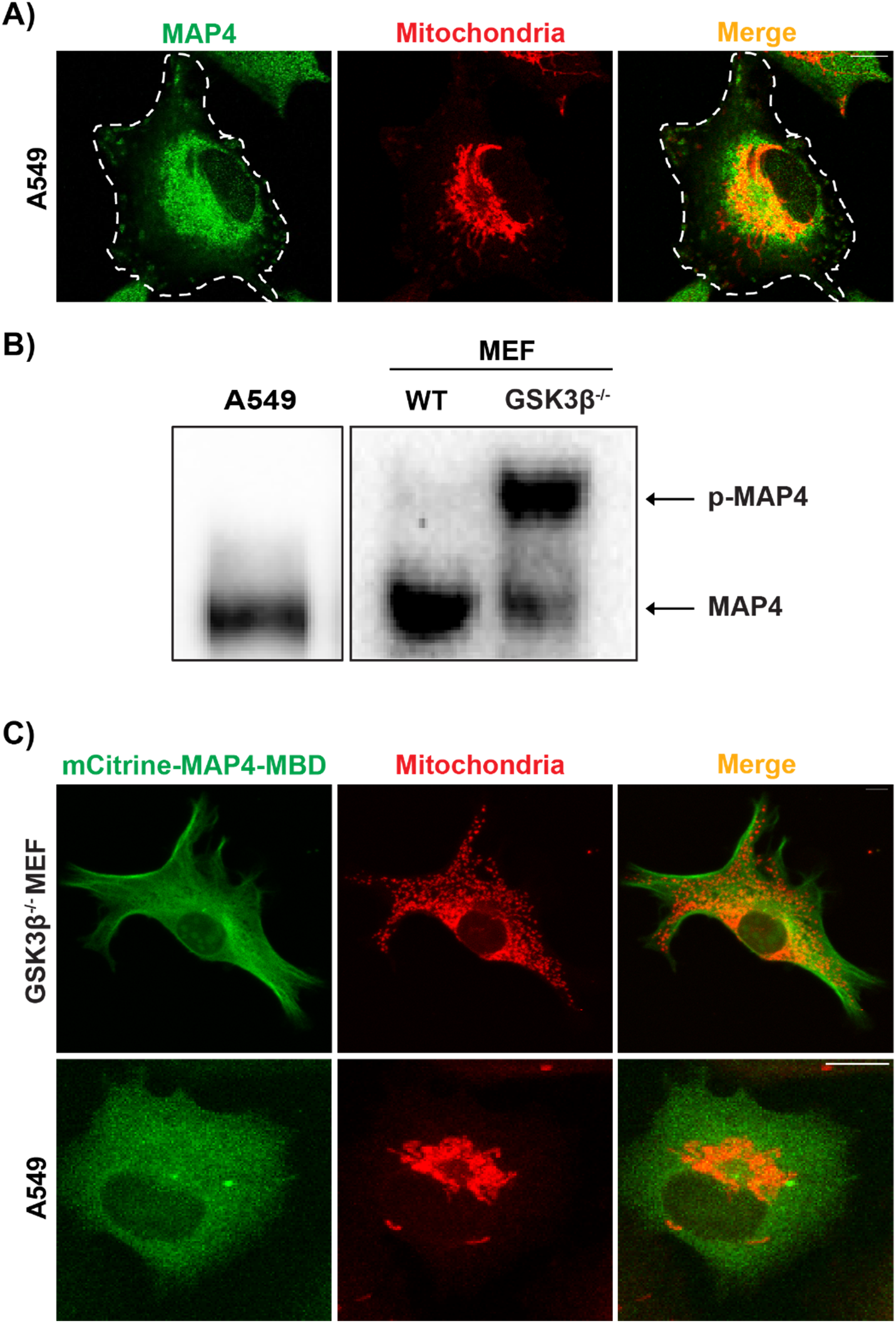
Perinuclear mitochondrial clustering in cancer cells occurs independently of MAP4 phosphorylation. (A) Representative images of A549 cells immunostained for MAP4 (green) and mitochondria (red). (B) Phosphorylation-affinity electrophoresis followed by Western blot analysis of MAP4 in extracts from A549 cells, wild-type (WT) MEFs, and GSK3β^⁻/⁻^ MEFs (n = 3). (C) Representative images of GSK3β^⁻/⁻^ MEFs and A549 cells expressing the mCitrine-labeled MAP4-MBD (green) and immunostained for mitochondria (red). Scale bars, 10 µm.

To further test the involvement of MAP4, we expressed the mCitrine-tagged microtubule-binding domain of MAP4 (mCitrine-MAP4-MBD), which competes with endogenous MAP4 disrupting MAP4-dependent tethering and restores mitochondrial dispersal in GSK3β⁻/⁻ MEFs (Nabti et al., 2022, Fig. 3C). In A549 cells, mCitrine-MAP4-MBD expression failed to alter mitochondrial distribution (Fig. 3C). Together, these results indicate that, despite a similar perinuclear mitochondrial phenotype and the ability to reprogram mitochondrial positioning through inhibiting GSK3β, the underlying mechanism in cancer cells is distinct from the MAP4 phosphorylation-dependent tethering mechanism described in GSK3β⁻/⁻ MEFs.

### 4. Mitochondrial but not global kinesin-1 transport is impaired in cancer cells

Given that MAP4 phosphorylation-dependent tethering does not account for mitochondrial clustering in cancer cells, we next sought to identify alternative mechanisms limiting kinesin-1-mediated transport in PI3K-hyperactive cancer cell lines. Because efficient mitochondrial movement to the cell periphery depends on an intact microtubule network, we first examined whether microtubule organization or stability is altered in cancer cells. Immunostaining of A549 cells with anti-tubulin antibody revealed an extensive and well-organized microtubule network (Fig. 4A). In addition, labeling with antibodies against acetylated and detyrosinated tubulin, markers of stabilized microtubules, showed a substantial population of stable microtubules (Fig. 4A). These observations indicate that the microtubule cytoskeleton in cancer cells is neither disrupted nor deficient in stability and suggest that the impaired peripheral transport of mitochondria in cancer cells is unlikely to arise from defects in the microtubule tracks themselves, but rather from altered regulation of kinesin-1.

**Figure 4.**
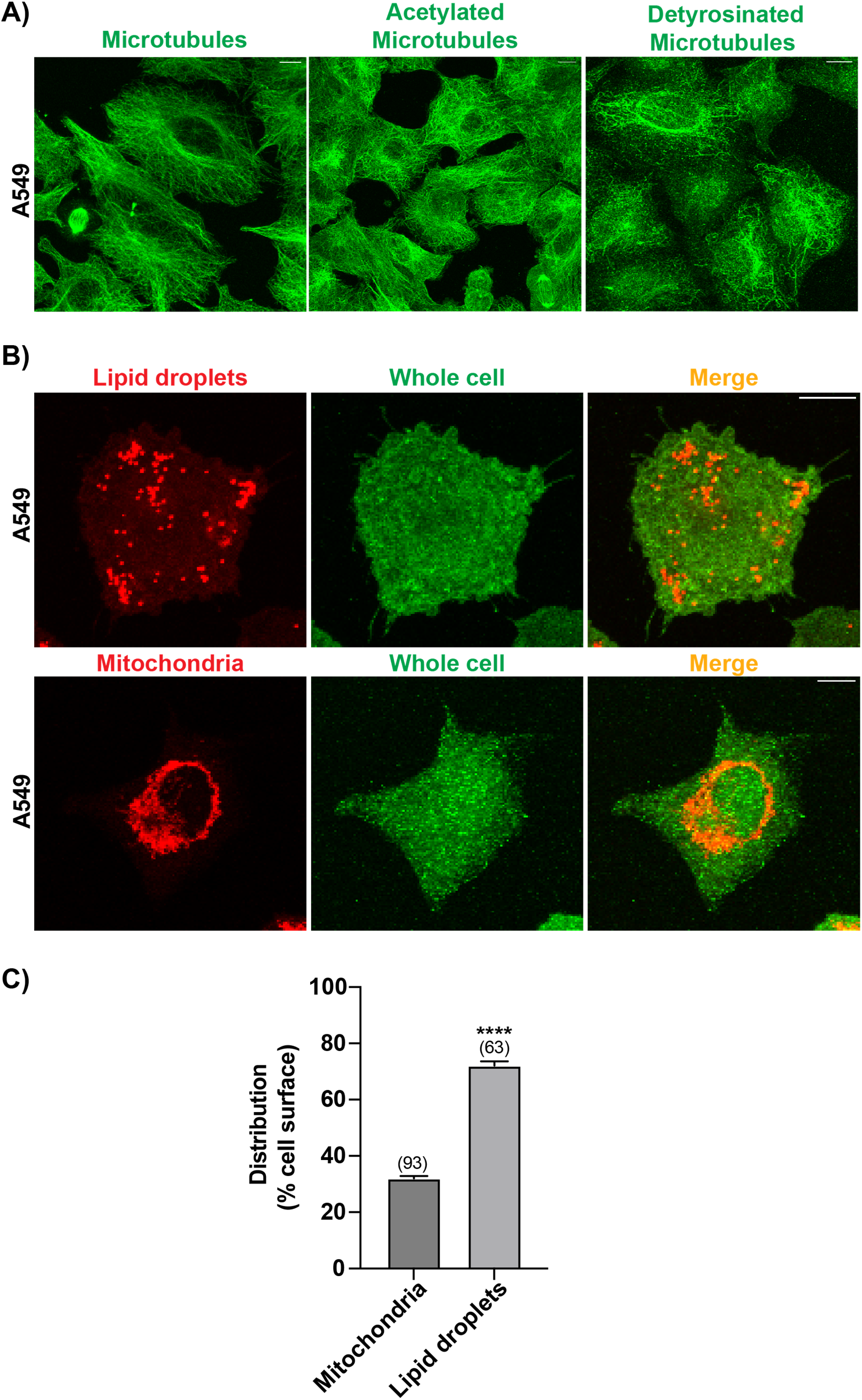
**Microtubule integrity is preserved despite selective inhibition of mitochondrial transport.**(A) Representative images of A549 cells immunostained for microtubules and for stable acetylated and detyrosinated microtubules (green). (B) Representative images of A549 cells stained for lipid droplets or mitochondria (red), with the whole-cell outline shown in green. Scale bars, 10 µm. (C) Quantification of mitochondrial and lipid droplet distribution, expressed as % of total cell surface area occupied by each organelle in A549 cells. Data are presented as mean ± SEM. ****P < 0.0001. The number of analyzed cells is indicated in parentheses.

To address this, we examined the distribution and dynamics of lipid droplets, a well-established kinesin-1 cargo. In fixed A549 cells, lipid droplets labeled with Nile Red were broadly dispersed throughout the cytoplasm, in contrast to the pronounced perinuclear clustering observed for mitochondria (Fig. 4B, C). Live-cell imaging further revealed marked differences in motility: whereas mitochondria remained largely confined to the perinuclear region with limited movement, lipid droplets exhibited robust, bidirectional transport along microtubules (Supplementray Fig). These observations indicate that kinesin-1 remains active and capable of efficiently transporting cargo in cancer cells. Thus, the impaired peripheral distribution of mitochondria reflects a cargo-specific defect rather than a global impairment of kinesin-1-driven transport.

### 5. Kinesin-1 association with mitochondria and phosphorylation status are unchanged in cancer cells

We next asked whether the mitochondria-specific transport defect arises from impaired motor recruitment or altered regulation of kinesin-1 on mitochondria. To address this, we examined kinesin-1 association with mitochondria isolated from untreated A549 cells, in which mitochondria are perinuclearly clustered, and from PX-866-treated cells, in which mitochondria are dispersed. Western blot analysis of purified mitochondrial fractions revealed clear association of kinesin-1 under both conditions, with no reduction in motor binding in untreated cells where mitochondria are perinuclearly clustered (Fig. 5A,B). We next assessed whether differential post-translational regulation of kinesin-1 through phosphorylation could account for its malfunction and the associated transport defect (Kumari and Ray., 2022). Phos-tag electrophoresis followed by immunoblotting showed that kinesin-1 is phosphorylated in both conditions, with no detectable differences in phosphorylation pattern, and no evidence for increased kinesin phosphorylation in the untreated cells (Fig. 5C).

Finally, to test whether opposing dynein activity contributes to mitochondrial clustering, we inhibited dynein using Dynarrestin. Dynein inhibition did not induce mitochondrial dispersal in A549 cells, indicating that perinuclear clustering is not maintained by dominant dynein-driven transport (Fig. 5D). As a control to verify the efficacy of Dynarrestin, we performed parallel experiments in GSK3β⁻/⁻ MEFs, where mitochondrial clustering is known to be dynein-dependent (Nabti et al., 2022). Consistent with previous findings, Dynarrestin treatment in these cells resulted in mitochondrial dispersal, confirming effective dynein inhibition (Fig. 5E).

Together, these findings demonstrate that kinesin-1 remains associated with mitochondria and exhibits a similar phosphorylation profile irrespective of mitochondrial distribution. Combined with the lack of effect of dynein inhibition, these results suggest that mitochondria-bound kinesin-1 is present but functionally inactive, pointing to a defect in motor activation rather than motor recruitment.

### 6. Miro-dependent cargoes exhibit perinuclear clustering in cancer cells

Because kinesin-1 recruitment and activity on mitochondria are regulated by the Miro adaptor complex, we asked whether impaired transport extends to another Miro-dependent cargo. Miro1 has been reported to be implicated in the motility of peroxisomes (Okumoto et al., 2018; Castro et al., 2018), and therefore we examined whether PI3K inhibition also alters peroxisomal positioning. In A549 cells, immunostaining revealed that peroxisomes, like mitochondria, were predominantly clustered in the perinuclear region under control conditions (Fig. 6). Strikingly, PI3K inhibition with PX-866 induced peroxisome dispersal, mirroring the redistribution observed for mitochondria (Fig. 6). These findings indicate that the transport defect in cancer cells is not restricted to mitochondria but instead affects both Miro cargoes. Together, our results support a model in which PI3K signaling modulates organelle positioning through a Miro-dependent mechanism, leading to perinuclear retention of organelles.

**Figure 5.**
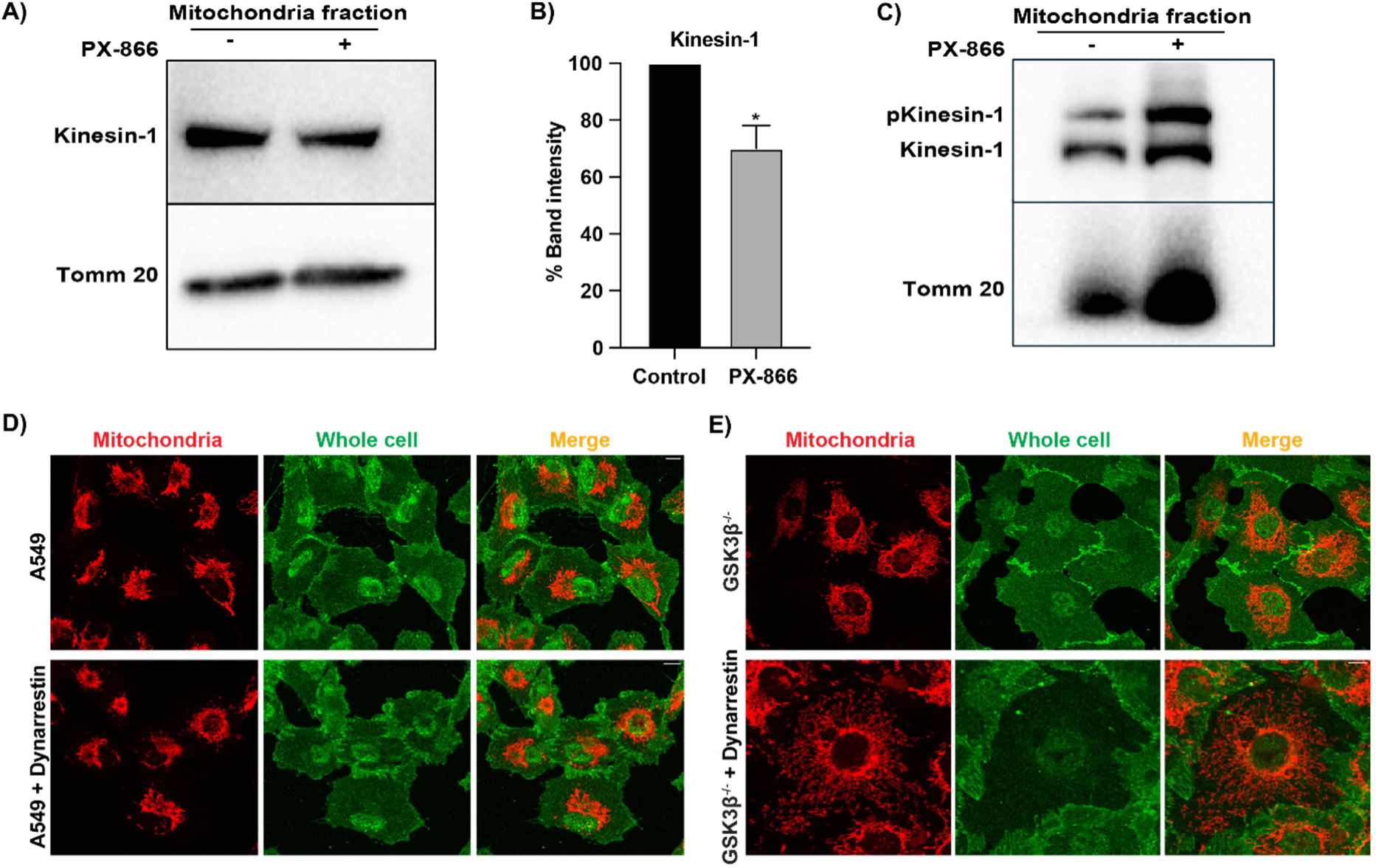
Mitochondria-associated kinesin-1 is present but functionally inactive in cancer cells. (A) Western blot and (B) densitometric analysis of kinesin-1 in mitochondria extracts from control and PX-866-treated A549 cells (n=3). Tomm 20 was used as a loading control. Results are mean ± SEM. *P<0.05. (C) Phosphorylation-affinity electrophoresis followed by Western blot analysis of kinesin-1 in mitochondria extracts from control and PX-866-treated A549 cells (n = 3). Tomm 20 was used as a loading control. (D) Representative images of untreated control A549 cells and cells treated with Dynarrestin stained for mitochondria (red), with the whole-cell outline shown in green. (E) Representative images of untreated control GSK3β^⁻/⁻^ MEFs and cells treated with Dynarrestin stained for mitochondria (red), with the whole-cell outline shown in green. Scale bars, 10 µm.

**Figure 6.**
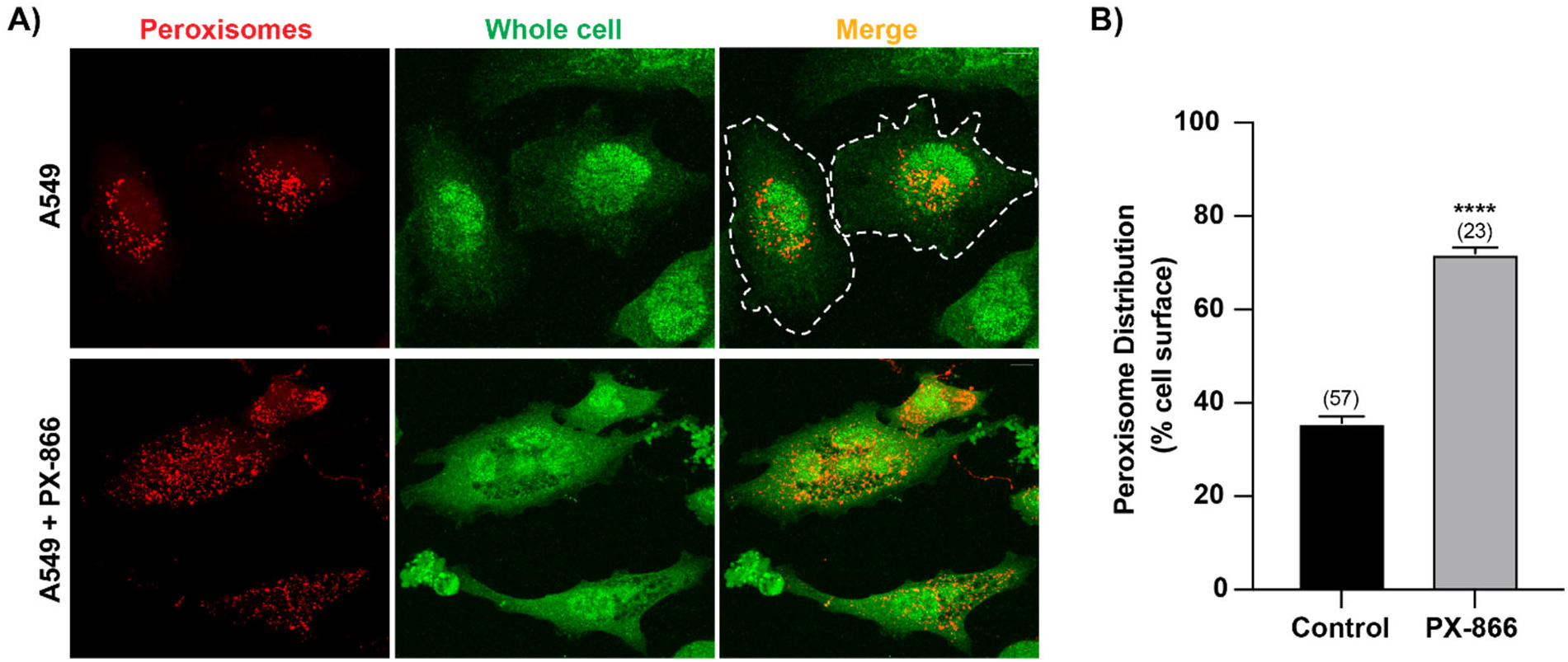
Peroxisomes exhibit similar distribtuion as mitochondria in PI3K-hyperactive cancer cells. (A) Representative images of untreated A549 cells and PX-866-treated cells expressing mCherry-tagged Peroxisomal Targeting Signal 1 to label peroxisomes (red), with the whole-cell outline shown in green. Scale bars, 10 µm. (B) Analysis of peroxisomes distribution, expressed as % of total cell surface area, in untreated and PX-866-treated A549 cells. Results expressed as mean ± SEM. ****P<0.0001. The number of analyzed cells is shown in parentheses.

### 7. Perinuclear calcium accumulation drives mitochondrial clustering through Miro signaling

Miro proteins contain EF-hand domains that sense elevated local calcium concentrations and stall kinesin-1-mediated anterograde transport of mitochondria (Saotome et al., 2008; Wang and Schwarz, 2009; MacAskill et al., 2009; Chen and Sheng, 2013). We therefore tested whether spatially restricted calcium accumulation could account for perinuclear mitochondrial clustering. Live-cell caclium imaging in A549 cells revealed a pronounced perinuclear calcium signal, which was reduced following PI3K inhibition with PX-866 (Fig. 7A). These data indicate that PI3K signaling regulates the intracellular distribution of calcium.

**Figure 7.**
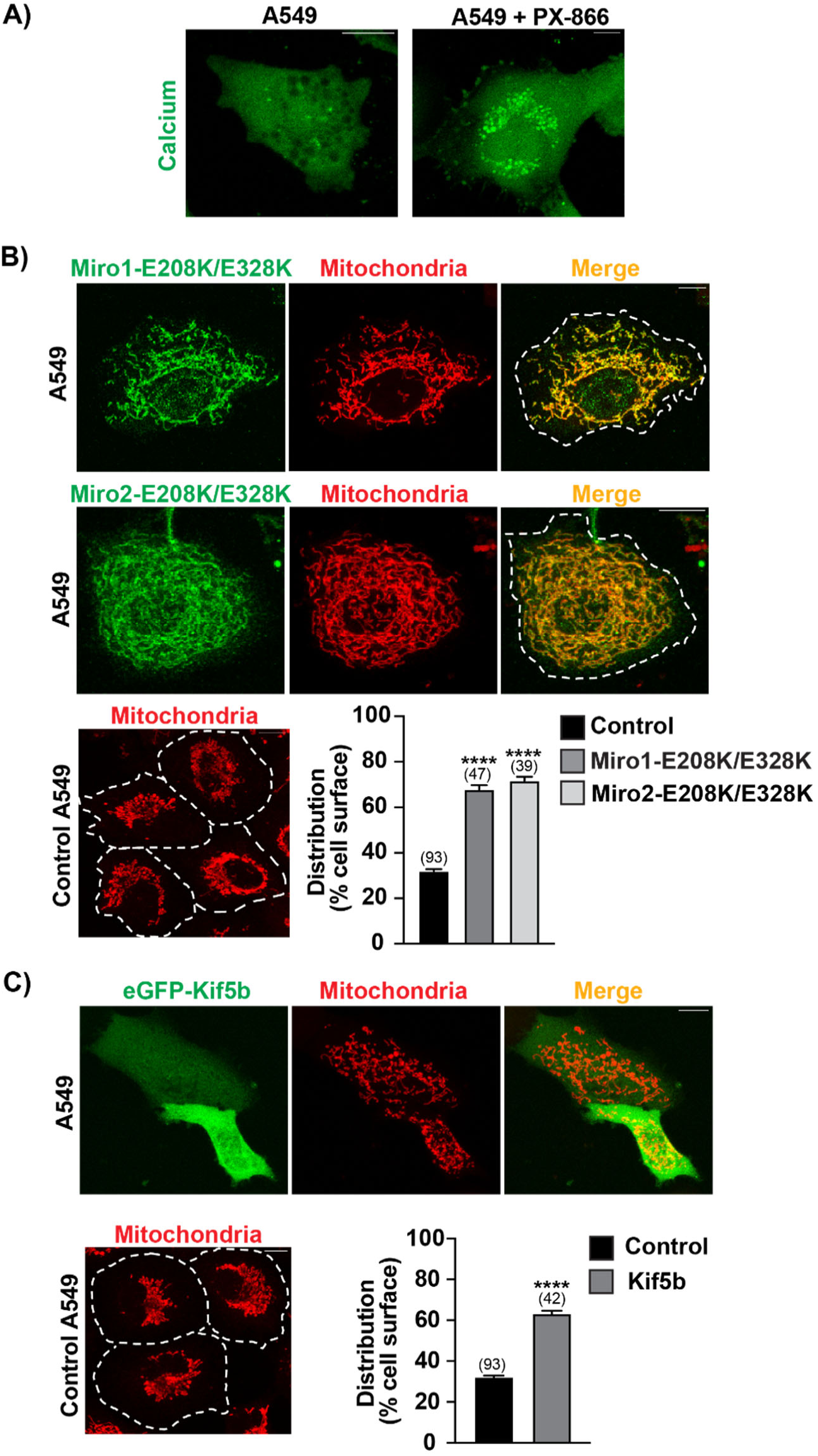
Calcium-dependent Miro signaling drives perinuclear mitochondria clustering through kinesin-1 inhibition. (A) Representative images of untreated A549 cells and PX-866-treated cells stained with Fluo-8 AM to label calcium (green). (B) Representative images and analysis of mitochondria distribution (red) in non-transfected control A549 cells and cells expressing myc-tagged calcium-insensitive mutatnts of Miro1 (Miro1 E208K/E328K) or Miro2 (Miro2 E208K/E328K) (green). (C) Representative images and analysis of mitochondria distribution (red) in non-transfected control A549 cells and cells over-expressing eGFP-tagged motor-domain of kinesin-1 (eGFP-Kif5b, green). Mitochondria distribution is represented as % of total cell surface area. Results expressed as mean ± SEM. ****P<0.0001. The number of analyzed cells is shown in parentheses.

We next tested whether this perinuclear calcium signal controls mitochondrial positioning through Miro. To disrupt calcium sensing by Miro, we expressed myc-tagged Miro1 or Miro2 mutants carrying EF-hand mutations that abolish calcium binding. Expression of either calcium-insensitive Miro variant promoted mitochondrial dispersal, in contrast to the perinuclear clustering observed in control cells (Fig. 7B). Thus, calcium sensing by Miro is required to maintain perinuclear mitochondrial clustering in A549 cells.

Finally, we asked whether sequestration of kinesin-1 could contribute to mitochondrial transport inhibition downstream of Miro-dependent calcium signaling. Previous studies have proposed that calcium-dependent transport arrest involves inhibitory interactions of kinesin-1 with either Miro or SNPH (Wang and Schwarz, 2009; Chen and Sheng, 2013). To test this, we expressed an eGFP-tagged kinesin-1 heavy chain (eGFP-KIF5B), reasoning that increasing motor abundance might overcome this inhibition, as previously demonstrated (Wang and Schwarz, 2009). In A549 cells expressing eGFP-KIF5B, mitochondria exhibited a dispersed cytoplasmic distribution, in contrast to the predominantly perinuclear clustering observed in non-transfected control cells (Fig. 7C), indicating restoration of anterograde transport.

Together, these findings identify perinuclear calcium accumulation as a key regulator of mitochondrial positioning in cancer cells. We propose that PI3K-dependent calcium signaling activates Miro-mediated inhibition of kinesin-1, thereby retaining mitochondria and other Miro-dependent cargoes near the nucleus.

### 8. Lysosomal calcium release through TRPML1 maintains perinuclear mitochondrial clustering

Because the perinuclear calcium signal appeared in discrete rounded compartments, we next sought to identify its subcellular source. Co-staining with LysoTracker showed that the calcium-enriched structures correspond to lysosomes (Fig. 8A). Notably, PI3K inhibition with PX-866 reduced lysosomal calcium accumulation, indicating that PI3K signaling promotes the buildup of calcium within perinuclear lysosomes (Fig. 8A). This finding leads to the intriguing possibility that Miro on the surface of mitochondria is activated to inhibit kinesin-1 through crosstalk between lysosomes and mitochondria. One possible mechanism would involve local release of the calcium buffered within the lysosomes. To test this, we focused on TRPML1 because this lysosomal calcium-release channel has been implicated in lysosome-mitochondria communication and calcium transfer at organelle contact sites (Peng et al., 2020). To test whether TRPML1-dependent calcium release is required for mitochondrial clustering, we expressed an HcRed-tagged dominant-negative TRPML1 mutant. Inhibition of TRPML1 caused mitochondria to redistribute from a perinuclear cluster to a dispersed cytoplasmic network (Fig. 8B). In contrast, expression of HcRed-tagged wild-type TRPML1 did not detectably alter mitochondrial distribution (Fig. 8B), indicating that mitochondrial dispersal results specifically from disruption of TRPML1-dependent calcium release rather than nonspecific effects of protein expression.

**Figure 8.**
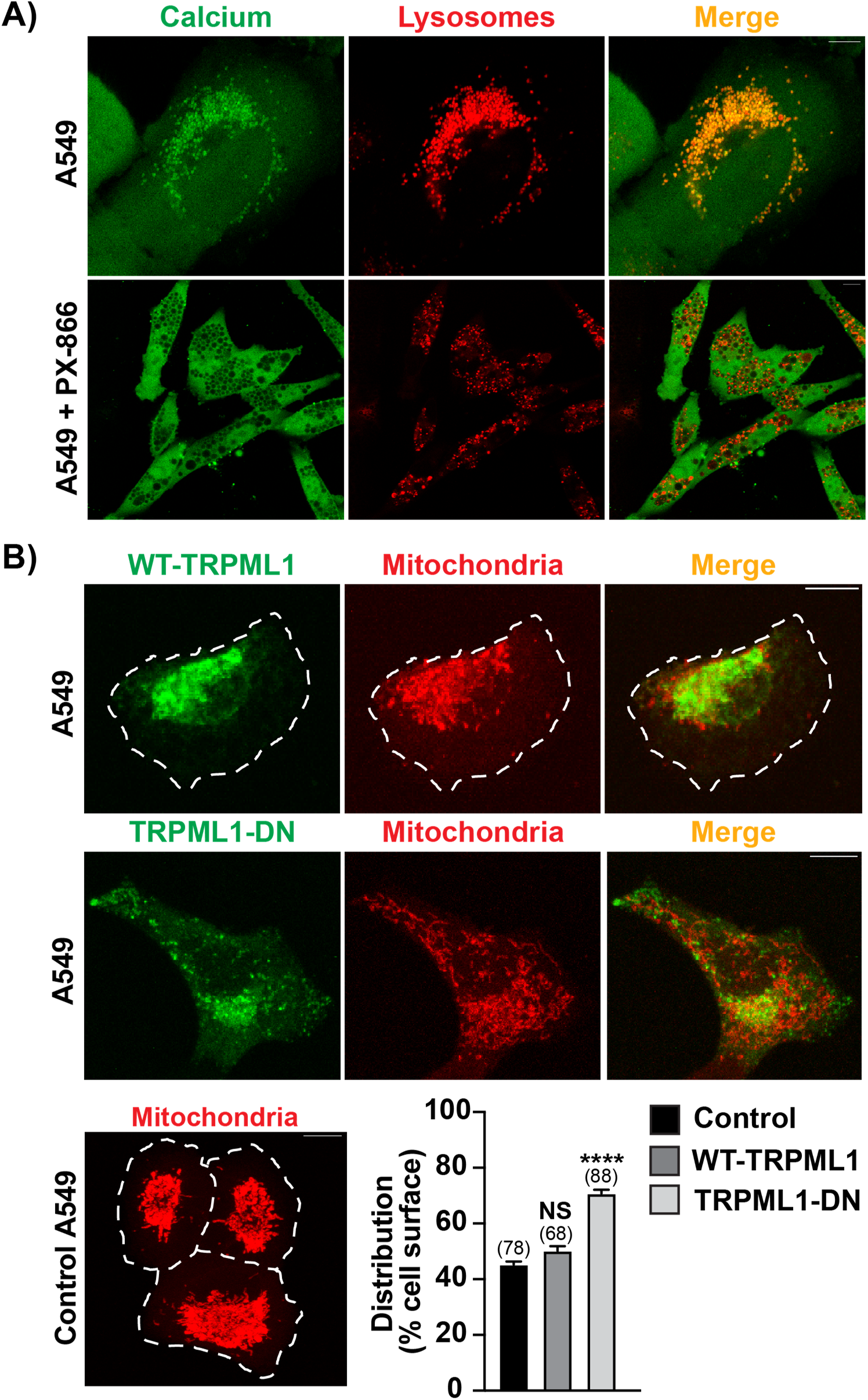
Lysosomal Calcium signaling through TRPML1 drives mitochondrial clustering. (A) Representative images of untreated A549 cells and PX-866-treated cells stained with Fluo-8 AM to label calcium (green) and LysoTracker to label lysosomes (red). (B) Representative images and analysis of mitochondria distribution (red) in non-transfected control A549 cells and cells expressing HcRed-tagged WT-TRPML1 or a dominant-negative mutant (TRPML1-DN) (green). Mitochondria distribution is represented as % of total cell surface area. Results expressed as mean ± SEM. **^NS^**P>0.05 and ****P<0.0001. The number of analyzed cells is shown in parentheses.

Together, these results show that calcium accumulates in perinuclear lysosomes in a PI3K-dependent manner and that TRPML1-mediated lysosomal calcium release is required to maintain perinuclear mitochondrial clustering. This places lysosomal calcium signaling upstream of Miro-dependent control of mitochondrial transport and reveals an additional function for lysosome-mitochondria communication: regulation of mitochondrial positioning within cancer cells.

## Discussion

Our study identifies organelle positioning as a functionally important output of oncogenic PI3K signaling. PI3K is classically understood to promote cancer progression through effects on growth, survival, metabolism, and transcriptional regulation (Fruman et al., 2017). Our findings add a spatial dimension to this view by showing that PI3K signaling also controls intracellular organization through lysosomal calcium-dependent regulation of organelle transport. Specifically, we identify a PI3K-lysosomal calcium-Miro pathway that suppresses kinesin-1-mediated mitochondrial transport and maintains perinuclear mitochondrial clustering.

Mitochondria and lysosomes are now recognized as dynamic interacting organelles that form membrane contact sites and coordinate mitochondrial fission, lysosomal dynamics, and calcium exchange (Wong et al., 2018; Peng et al., 2020; Rizzollo and Agostinis, 2025). Our findings build on this framework by showing that lysosomal calcium signaling can also regulate mitochondrial long-range positioning by controlling the activity of the Miro-kinesin transport machinery. This expands the functional consequences of lysosome-mitochondria crosstalk from local organelle communication to global remodelling of the intracellular landscape. This mechanism also places lysosomes more centrally in the control of invasive cancer cell behavior. Lysosomes are increasingly viewed as signaling hubs that coordinate nutrient sensing, autophagy, stress adaptation, membrane trafficking, and tumor progression (Lamming and Bar-Peled, 2019; Machado et al., 2021; Settembre and Perera, 2024). TRPML1-dependent lysosomal calcium signaling has been linked to mTORC1 activation, purinergic signaling, cancer cell migration, invasion, and tumor growth (Li et al., 2016; Xu et al., 2019; Frey et al., 2024; Fan et al., 2024). Our work adds organelle transport to this network of lysosome-regulated cancer processes. By linking TRPML1-dependent calcium release to Miro-dependent inhibition of kinesin-1, we identify a mechanism through which lysosomes can directly shape mitochondrial positioning and, consequently, invasive potential.

Our findings provide a mechanistic explanation for previous observations that PI3K inhibition promotes mitochondrial redistribution and tumor cell invasion. Caino and colleagues showed that PI3K therapy can drive trafficking of energetically active mitochondria toward the cortical cytoskeleton, where they support membrane dynamics, focal adhesion turnover, and invasion (Caino et al., 2015). The lysosomal calcium-dependent transport switch we describe may underlie this adaptive response, placing lysosomal calcium signaling as a key link between oncogenic PI3K activity, mitochondrial trafficking, and invasive adaptation. Mechanistically, this pathway is distinct from other routes to perinuclear mitochondrial clustering. We previously showed that loss of GSK3β in fibroblasts promotes mitochondrial clustering through MAP4-dependent tethering to microtubules (Nabti et al., 2022). In cancer cells, however, mitochondrial clustering does not appear to depend on MAP4. Instead, the defect acts at the level of cargo-specific motor activation through the Miro adaptor complex. This distinction is important because it shows that similar mitochondrial positioning phenotypes can arise through different molecular mechanisms.

Our findings help distinguish between proposed mechanisms of calcium-dependent mitochondrial transport arrest. The persistence of kinesin-1 on clustered mitochondria argues against the “motor-detachment” model, in which calcium binding to Miro releases kinesin from mitochondria, as the principal explanation for perinuclear clustering (MacAskill et al., 2009). Instead, our observations are compatible with inhibition of mitochondria-associated kinesin-1 through either direct Miro binding or regulation involving SNPH. In the “Miro-binding” model, calcium-bound Miro engages the kinesin motor domain and prevents its interaction with microtubules (Wang and Schwarz, 2009), whereas the “engine-switch and brake” model proposes that SNPH captures kinesin-1 from the Miro-TRAK complex, inhibits its ATPase activity, and anchors mitochondria to microtubules (Chen and Sheng, 2013). Mitochondrial dispersal following KIF5B overexpression is consistent with increased motor abundance overcoming inhibitory regulation, although this rescue does not identify the inhibitory partner. A contribution of SNPH is particularly plausible given that its depletion redistributes mitochondria from the perinuclear region to the cortical cytoskeleton in cancer cells (Caino et al., 2016), raising the possibility that lysosomal calcium regulates this transport restraint through Miro.

Molecular reconstitution studies support an alternative “static anchor” mechanism in which SNPH generates resistance that opposes both kinesin-1 and dynein-driven movement, rather than arresting transport through direct motor inhibition (Canty et al., 2023). This tethering principle parallels our previous findings in GSK3β-deficient fibroblasts, where phosphorylated MAP4 associates with the cargo-motor complex and tethers cargo to microtubules, impairing kinesin-1 force generation and favoring dynein-dependent perinuclear accumulation (Nabti et al., 2022). Thus, whereas SNPH-mediated anchoring can arrest movement in both directions, MAP4-dependent tethering biases transport toward the nucleus. Although our cancer-cell findings distinguish the current mechanism from MAP4-dependent tethering, they do not completely exclude an analogous anchoring mechanism involving SNPH. Whether Miro-dependent calcium sensing restrains mitochondrial transport through direct Miro-kinesin binding or SNPH-mediated motor inhibition and mechanical anchoring therefore remains to be established.

The parallel redistribution of peroxisomes and mitochondria following PI3K inhibition raises the possibility that PI3K signaling coordinates the positioning of metabolically interdependent organelles. Miro1 localizes to peroxisomes and has been implicated in their motility (Okumoto et al., 2018; Castro et al., 2018), making Miro-dependent calcium signaling a candidate shared regulator, although its role in calcium-dependent peroxisomal transport arrest remains unresolved. Such coordination could have consequences beyond transport. Peroxisomes and mitochondria have overlapping functions in reactive oxygen species metabolism, lipid synthesis, fatty acid β-oxidation, and innate immunity, involving the exchange of metabolic intermediates and, in some cases, enzymes present in both organelles (Covill-Cooke et al., 2021). Their relationship also extends to biogenesis, with proposed trafficking of mitochondria-derived vesicles to peroxisomes and mitochondrial contributions to peroxisome formation in mammalian cells (Neuspiel et al., 2008; Sugiura et al., 2017). Coordinating their distribution could therefore help maintain these functional interactions as cancer cells reorganize their mitochondrial network. Supporting the importance of peroxisomal positioning, impaired trafficking has been associated with oxidative stress and lipid peroxidation in non-cancer models (Wali et al., 2016), while transport-dependent contacts with lipid droplets regulate lipid mobilization during fasting (Kong et al., 2020). We therefore speculate that peroxisomal redistribution could reshape organelle contacts, metabolite exchange, and local redox control, potentially aligning peroxisomal functions with the metabolic demands of peripheral mitochondria during invasive adaptation. Determining whether this redistribution requires calcium sensing by peroxisomal Miro, and whether selectively altering peroxisomal positioning affects metabolic cooperation or invasion, would establish whether peroxisomes actively contribute to the adaptive response to PI3K inhibition.

The therapeutic implications of being able to control mitochondrial localization are significant. We show that GSK3β inhibition restores perinuclear mitochondrial positioning and suppresses the increased invasion induced by PI3K inhibition. This indicates that mitochondrial redistribution is not merely a marker of invasive adaptation, but a reversible and targetable process. GSK3β is a direct downstream node of PI3K-Akt signaling, with Akt-mediated phosphorylation inhibiting GSK3 activity (Cross et al., 1995). Lithium salts, which inhibit GSK3 among other targets, are already clinically established in psychiatry, although their narrow therapeutic window and pleiotropic effects limit direct extrapolation to oncology (Snitow et al., 2021). More importantly, selective GSK3β inhibitors have now entered cancer clinical development. Elraglusib/9-ING-41 has been evaluated in patients with advanced malignancies and, in a phase 2 trial in metastatic pancreatic ductal adenocarcinoma, improved overall survival (Carneiro et al., 2024; Mahalingam et al., 2026). These clinical advances make GSK3β inhibition a particularly compelling therapeutic entry point for targeting the increased metastatic potential of PI3K pathway modulation. By showing that GSK3β inhibition can uncouple PI3K inhibition from mitochondrial dispersal and invasion, our results suggest a broader therapeutic principle and raise the possibility that combining PI3K-targeted therapy with agents that restrain pro-invasive organelle redistribution may reduce unwanted adaptive responses. This idea will require validation in vivo, but it provides a mechanistic rationale for considering organelle positioning as part of therapeutic response.

In addition to GSK3β, TRPML1-dependent lysosomal calcium signaling represents a second therapeutically actionable node in this pathway. TRPML1 has been linked to several cancer-relevant processes, including migration, invasion, tumor growth, metabolic signaling, and cancer stem cell maintenance (Xu et al., 2019; Frey et al., 2024; Fan et al., 2024). These studies suggest that TRPML1-dependent lysosomal calcium signaling supports multiple features of malignant progression and our work adds organelle positioning to this list of TRPML1-regulated cancer processes. Therefore, targeting TRPML1-dependent lysosomal calcium signaling may affect cancer progression not only through lysosomal function, metabolism, and survival, but also through disruption of the spatial organization that supports invasion.

Collectively, our findings define a PI3K-lysosomal calcium-Miro signaling axis that controls mitochondrial positioning and cancer cell invasion. More broadly, they show that malignant behavior is shaped not only by changes in gene expression and metabolism, but also by active remodeling of the intracellular landscape. Connecting oncogenic signaling to lysosome-mitochondria communication, motor regulation, and invasion, places organelle positioning within the core regulatory logic of cancer cell plasticity. It also highlights a therapeutically relevant concept: targeting how cancer cells organize their organelles may provide a way to limit invasive adaptation downstream of oncogenic signaling.

## Materials & Methods

### Cell culture and Treatments

Adenocarcinomic human alveolar basal epithelial cells (A549), human glioblastoma cells (LN229), hormone-dependent breast cancer cells (MCF-7) and GSK3β-knockout mouse embryonic fibroblasts (GSK3β^-/-^ MEFs) were cultured in Dulbecco’s modified Eagle’s medium (DMEM, D5796, Sigma) or RPMI-1640 (R0883, Sigma) supplemented with 10% fetal bovine serum (F0804, Sigma), penicillin and streptomycin (P4333, Sigma) in a humidified incubator with 5% CO2 at 37°C. For PI3K inhibition, cells were incubated overnight in 10 μM PX-866 (13055, Cell Signaling). For GSK3β inhibition, cells were incubated overnight in 25 mM lithium chloride (213233, Sigma). For cytoplasmic dynein inhibition, cells were incubated for 1 h in 100 μM Dynarrestin (SML2332, Sigma).

### Cell transfection

A549 cells were transiently transfected with the following plasmids: mCitrine-MAP4-MBD (mCitrine-MAP4-C-10, Addgene plasmid # 56382), mCherry-Peroxisomes-2 (Addgene plasmid # 54520), WT TRPML1 (Mucolipin1-pHcRed C1, Addgene plasmid # 62959), dominant-negative TRPML1 (Mucolipin1 D471-472K-pHcRed C1, Addgene plasmid # 62961), pRK5-myc-Miro1 E208K/E328K (Addgene plasmid # 47894), pRK5-myc-Miro2 E208K/E328K (Addgene plasmid # 47900) and eGFP-KIF5B (Addgene plasmid # 172203). Transfection was carried out using Lipofectamine 3000 Transfection Kit (L3000-015, Invitrogen), according to the manufacturer’s instructions. After transfection, cells were incubated for 24-48 hours for protein expression.

### Organelles and Calcium staining

Cells grown on glass coverslips in 24-well plates or glass-bottom culture dishes were incubated at 37 °C in culture media supplement with 100 nM MitoTracker Deep Red FM (M22426, Molecular Probes, Invitrogen) or 100 nM MitoTracker Green FM (M7514, Molecular Probes, Invitrogen) for 30 min, 1 μg/mL Nile Red (N1142, Thermo Fisher Scientific) for 10 min, 100 nM LysoTracker Red DND-99 (L7528, Thermo Fisher Scientific) for 1 h, or 4 μM Fluo-8 AM calcium binding dye (ab142773, Abcam) for 1h. Cells were then washed with culture media.

### Cell immunofluorescence staining

Cells grown on glass coverslips in 24-well plates were fixed with 4% paraformaldehyde for 15 min and then permeabilized using 0.5% Triton X-100 for 10 min. Permeabilization was followed by 30 min blocking in 1% BSA + 0.1% Tween solution. The cells were incubated overnight with primary antibodies against pAKT (Ser437 D9E XP, Cell Signaling), β-catenin (1:500, MA1-301, Invitrogen), MAP4 (1 μg/ml, A301-489A, Bethyl Laboratories, Inc), Alpha-Tubulin (1:500, ab7750, Abcam), Alpha-Tubulin Acetyl K40 (1:500, ab24610, Abcam), Detyrosinated Tubulin (1:250, ab3201, Milipore), c-Myc (1:500, SC-40, Santa Cruz) at 4 °C. Cells were then washed with PBS buffer, incubated with secondary antibodies (1:250) for 1 h at room temperature and finally mounted onto glass slides with mounting media (Vectashield, LSBio). The cells were subsequently imaged using Leica TCS SP8 X Fluorescence Microscope (Leica, Germany) and acquired images analyzed using ImageJ software.

### Mitochondria purification

Mitochondria were isolated from untreated or PX-866-treated A549 cells using the Pierce mitochondria isolation kit for mammalian cells (89874, Thermo Scientific) based on Dounce homogenization method. For each condition, cells from two 10 cm culture dishes were harvested, lysed by Dounce homogenization in isolation buffer supplemented with protease inhibitors, and centrifuged at 700 × g to remove nuclei and cell debris. Mitochondria were then pelleted from the supernatant by centrifugation at 12,000 × g, washed in isolation buffer, resuspended in Laemmeli buffer and processed immediately for downstream analysis.

### Western blotting

Samples were fractionated at 200V for 1hr 30min on a Mini Protean Tetra Cell (Bio-Rad, UK) using 8% SDS PAGE gels or SuperSep^TM^ Phos-tag^TM^ pre-cast gels (# 198-17982, Wako, Japan) for the phosphorylation-affinity electrophoresis. Proteins were blotted onto polyvinylidene fluoride membranes (PVDF) for 1h 30min at 100V. Anti-pAKT (Ser437 D9E XP, Cell Signaling), Anti-AKT (C67E7, Cell Signaling), Anti-MAP4 (1:1000, sc-390286, Santa Cruz Biotechnology), anti-Kinesin-1 (1:1000, AKIN01, Cytoskeleton), anti-Tomm20 (1:1000, MABT166, Milipore) and Anti-GAPDH (1:10000, 14C10, Cell Signaling) were used for Western blotting. Protein bands were detected using the ChemiDoc MP Imaging system (Bio-Rad).

### Cell Invasion Assay

Cell invasion assays were performed using Corning BioCoat Matrigel Invasion Chambers (354480, Corning) according to the manufacturer’s instructions. Briefly, A549 cells suspended in serum-free medium in the presence or absence of PX-866, or PX-866 plus LiCl, were seeded into Matrigel-coated invasion inserts or control inserts lacking Matrigel. Medium supplemented with 5% FBS was added to the lower chamber as a chemoattractant. After 22 h incubation, non-invading cells were removed from the upper surface of the membrane using cotton swabs. Cells that had invaded through the membranes were fixed and stained using the Diff-Quik staining kit (9990700, Epredia). The membrane was then excised from the insert and mounted onto glass slides for imaging and quantification. Percent invasion was calculated as the ratio of the mean number of cells invading through Matrigel-coated inserts to the mean number of cells migrating through control inserts, multiplied by 100.

### Analysis of organelles distribution

Distribution of labeled mitochondria, lipid droplets and peroxisomes was analyzed using ImageJ. The distribution was represented as percentage of whole cell surface area and was calculated according to the formula (ROI^M^/ROI^C^*100), where ROI^M^ and ROI^C^ represent Regions of Interests manually drawn around the distributed organelles and whole cell, respectively.

## Acknowledgements

This work was supported in part by Al Jalila Foundation grant number AJF2023-151. The research was partially carried out using Core Technology Platform resources at New York University Abu Dhabi.

